# Psychosis as a Phase Transition in Developmental World-Model Learning

**DOI:** 10.64898/2026.12.23.776360

**Authors:** Kenji Morita, Takao K. Hensch, Arvind Kumar

## Abstract

Acquiring an internal model of the world is essential for adaptive behavior and may be disrupted in schizophrenia. Meta–reinforcement learning and predictive coding offer complementary accounts of internal-model acquisition, but their integration within neural circuits remains unclear. Likewise, how neurodevelopmental alterations implicated in schizophrenia give rise to distinct symptom domains is poorly understood. We constructed a neural circuit model that integrates meta–reinforcement learning and predictive coding through feedback alignment, a process in which neural connections autonomously align during learning. In this model, the combination of excitation–inhibition imbalance and excessive developmental plasticity induced a phase transition from alignment to anti-alignment, reversing the direction of learning. This shift produced motivational impairments and credit misassignment, offering computational candidates of negative and positive symptoms, respectively. These findings identify a potential circuit mechanism linking developmental perturbations to schizophrenia-related dysfunction and generate testable predictions about the emergence of symptom-relevant learning impairments.

## Introduction

Acquisition of an internal model/representation of the world is pivotal for adaptive behavior, and its impairment is suggested to underlie psychiatric disorders, such as schizophrenia ^1^. One way to acquire an internal-model is meta-Reinforcement-Learning (meta-RL) ^2, 3^. In this framework, the prefrontal cortex (modeled as a recurrent neural network (RNN)), together with the basal ganglia ^4^, is trained by reward-prediction-error (RPE) encoded by dopamine (DA) ^5, 6^. Such learning could be supported by autonomous alignment of prefrontal-basal ganglia/midbrain connections ^7, 8^ through a mechanism called Feedback-Alignment (FA) ^9^, a biologically plausible approximation of the Back-Propagation (BP) algorithm that is centrally used in modern AI. Cortical (prefrontal) excitation/inhibition (E/I) imbalance, which has been implicated in schizophrenia^10–14^, might degrade or reverse such alignments, thereby causing dysfunctions including motivational impairments reminiscent of <u>negative</u> disease symptoms ^8^.

Predictive coding is another mechanism by which to acquire an internal-model. In this framework, prefrontal-sensory cortical circuits are trained by sensory-prediction-error (SPE) ^15–17^. Impaired predictive-coding, in particular, abnormal strength or precision of predictions/priors has also been a major account of <u>positive</u> symptoms of schizophrenia, such as hallucination and delusion ^18–26^. These two processes, meta-RL and predictive coding, can thus be complementary to each other, and their integration is suggested ^27^ to be beneficial for constructing an appropriate internal-model of the world. How such integration might be biologically implemented in the brain, and how this may link meta-RL and predictive coding to schizophrenia remain unclear. The present work addressed both of these issues computationally.

We constructed a neural circuit model linking the prefrontal cortex, sensory cortex, and basal ganglia/midbrain, drawing on previous models (Fig. 1a). Our starting point was a biologically plausible model of meta-RL ^8^ (Fig. 1a(iv)), in which diverse dopamine signals convey multiple types of RPE ^28^. Through FA of connections linking the prefrontal cortex with the basal ganglia/midbrain, this model learns internal representations of task states. We then extended the model to incorporate predictive coding. Rather than allowing sensory information to flow only toward the prefrontal cortex, we introduced two-way interactions: the prefrontal cortex sends predictions to the sensory cortex, while the sensory cortex returns signals reflecting mismatches between predictions and sensory input. Within the sensory cortex, units representing predictions and prediction errors also interact with one another (Fig. 1a(v),b). We asked whether FA could support predictive coding through these sensory connections, alongside the learning of task-state representations supported by the basal ganglia/midbrain circuit.

**Figure 1.**
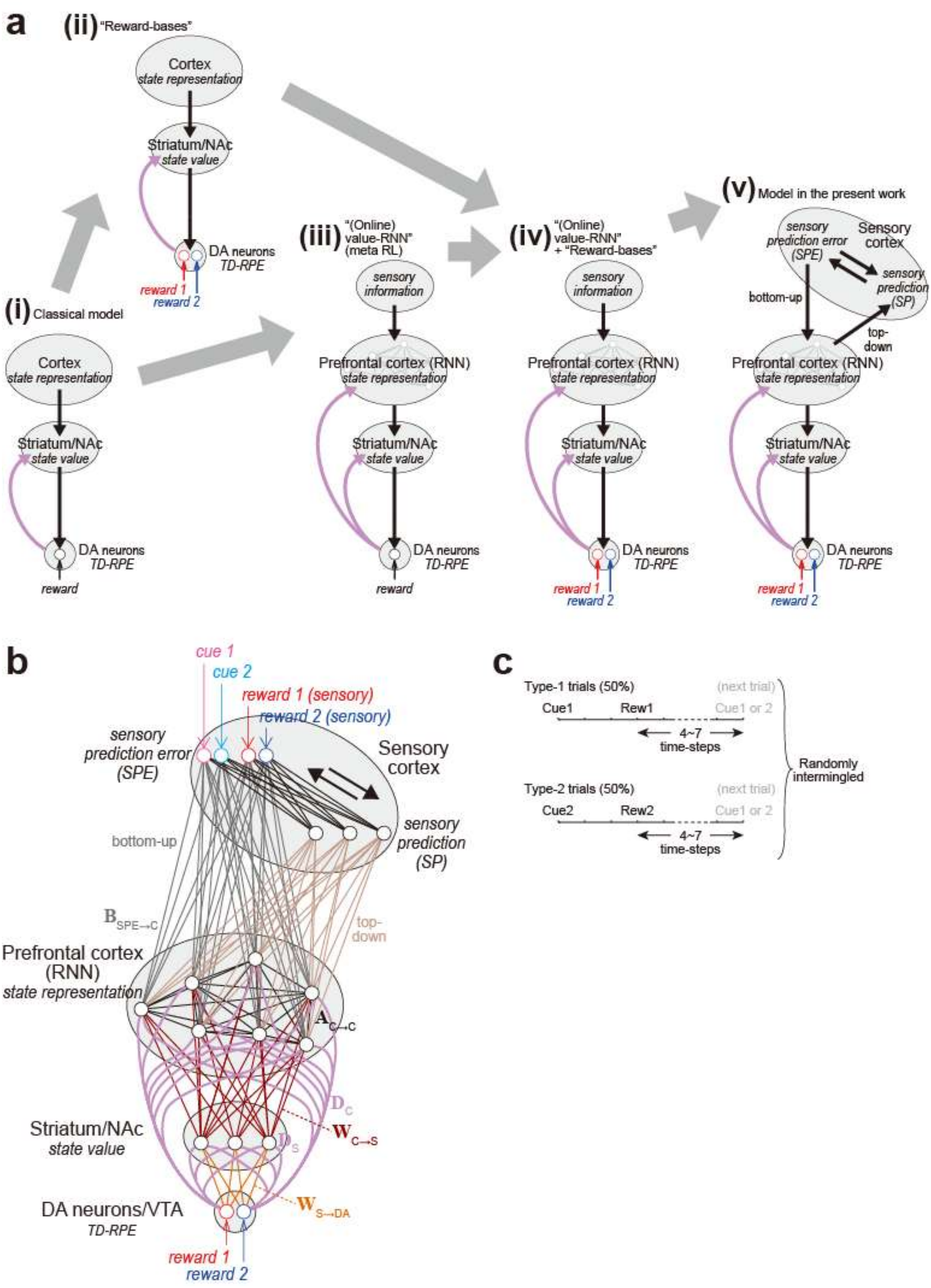
Model of the neural circuit encompassing prefrontal cortex, sensory cortex, basal ganglia and DA neurons with the simulated tasks. **(a)** Evolution of preceding models, made by others and ourselves, toward the one presented here. **(i)** Classical model. **(ii)** Encoding of one-dimensional RPE by uniform DA activity was replaced with multi-dimensional RPE encoding by heterogenous DA activities ^28^. **(iii)** Learning of state representation in the prefrontal RNN by RPE-encoding DA was incorporated, using Back-Propagation ^4^ or Feedback-Alignment ^7^. **(iv)** Both multi-dimensional RPE and state-representation learning were incorporated ^8^. **(v)** The model in the present study. Predictive coding in the sensory cortex was incorporated. **(b)** Detailed diagram of the model in the present study. **(c)** Simulated behavioral task (multiple cue-reward association task). There were two trial types (type 1: cue 1 followed by reward 1; type 2: cue 2 followed by reward 2), which were pseud-randomly intermingled with equal probabilities. Inter-trial-intervals (ITIs) were pseud-randomly varied.

Then, we examined how circuit dysfunction links to schizophrenia. Schizophrenia has been suggested to stem from neurodevelopmental alterations ^14, 29, 30^ related to plasticity occurring during a developmental Critical-Period (CP) ^31, 32^, which is tightly regulated by inhibitory neuron function ^33, 34^. Specifically, a heightened E/I ratio, due to weakened inhibition, has been long implicated in schizophrenia, especially in the frontal cortex ^10–14, 35^. Moreover, a hallmark of CP plasticity, dendritic spine pruning ^36–38^ and loss of gray matter volume ^39^ is enhanced in the neocortex and basal ganglia ^40^, including the expression of genes ^41–46^, as well as the activation/dysregulation of microglia ^47, 48^ related to this process. The mechanism by which these alterations give rise to the symptoms of schizophrenia remains unclear. Thus, we examined the effect of elevated prefrontal E/I ratio and abnormally heightened plasticity in sensory cortex and basal ganglia on the model’s behavior. Notably, we found that FA and sensory/reward predictions were affected in a manner that could explain both positive and negative symptoms of schizophrenia. We further explain the limited effect of antipsychotics on negative symptoms and offer a possible solution.

## Results

### Simulation of the circuit model in a task under two conditions for prefrontal E/I balance

We simulated the circuit model (Figs. 1a(v), 1b) in a cue–reward association task. Two trial types appeared at random with equal probability, separated by inter-trial intervals of variable length (Fig. 1c). In type 1 trials, cue 1 was followed by reward 1. In type 2 trials, cue 2 was followed by reward 2.

To model first a normal then a heightened prefrontal E/I balance, we initialized the weights onto the RNN units as random numbers drawn from a normal distribution (standard deviation = 1). These weights include the recurrent weights and the weights from the SPE units. We call their mean the "mean RNN weight", which serves as a proxy for prefrontal E/I balance. We tested two conditions: inhibition-dominant (mean = −0.2: normal balance) and excitation-dominant (mean = +0.2: heightened balance) initializations.

### Parallel Feedback-Alignments (FAs) emerge under typical prefrontal E/I ratio

With normal EI-balance initialization, across trials, the prefrontal E/I balance shifted further toward an inhibition-dominated regime. The mean weight decreased and the standard deviation barely changed (Fig. 2a). Three weight correlations all became positive: striatum→DA with DA→striatum (mesostriatal; Fig. 2b); prefrontal→DA with DA→prefrontal (mesocortical; Fig. 2c); and SP→SPE with SPE→SP in sensory cortex (Fig. 2d). Thus, feedback alignment (FA) emerged in all three connection pairs, which we call triple FAs (see Supplementary text and Fig. S1 for an intuitive explanation of FA, in comparison with BP).

**Figure 2.**
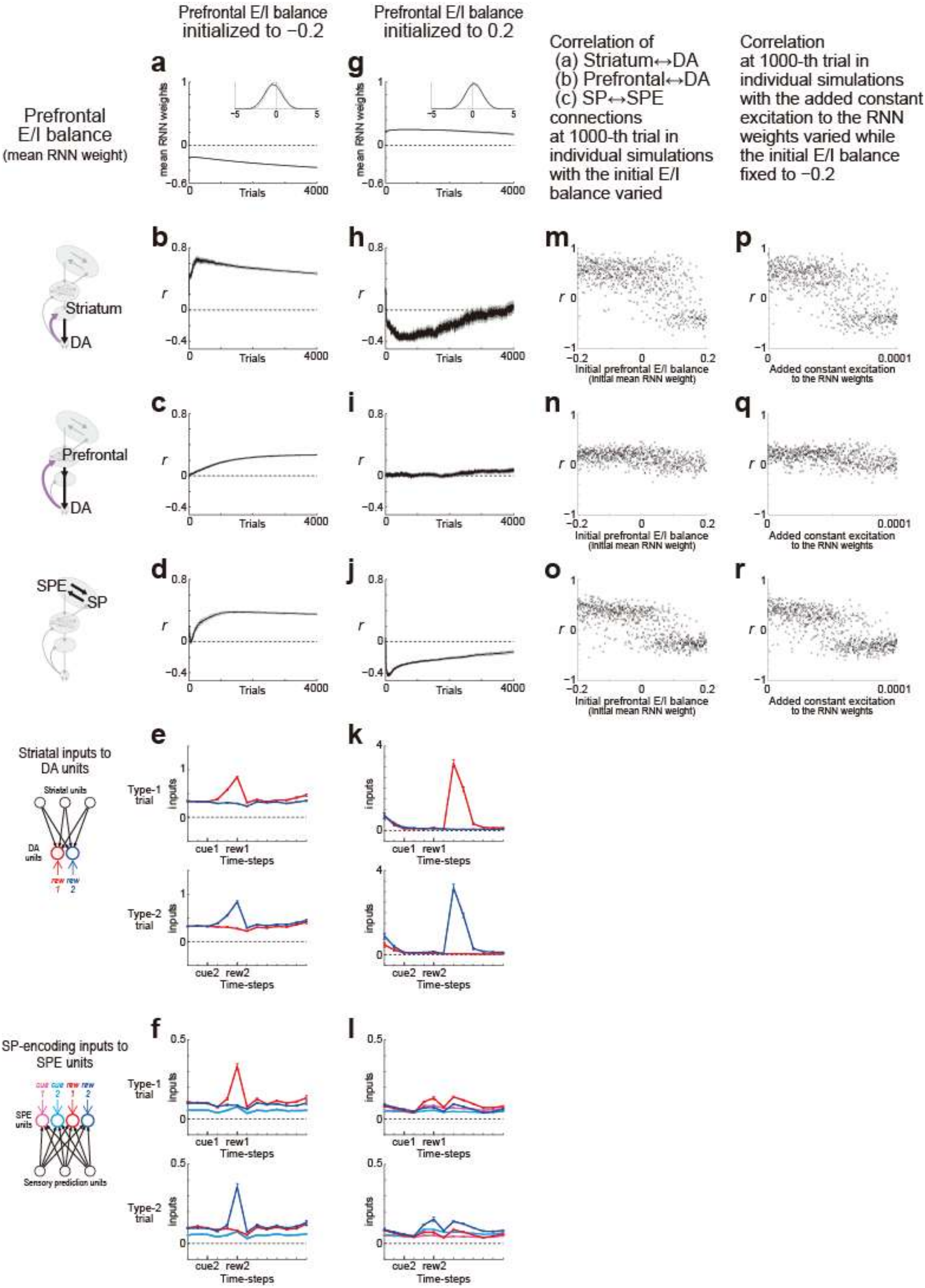
Triple FAs enable simultaneous meta-RL and predictive coding, while heightened prefrontal E/I ratio degrades or reverses them. **(a–f)** Mean RNN weight (prefrontal E/I balance) initialized as inhibition-dominant (−0.2). (a) Change in prefrontal E/I balance across trials. The inset shows the weight distribution at initialization (gray dashed) and at trial 4000 (black solid). (b–d) Change across trials in the correlation between striatum→DA and DA→striatum weights (b), between prefrontal(RNN)→striatum→DA and DA→prefrontal(RNN) weights (c), and between SP→SPE and SPE→SP weights (d). In (c), the first term is the product of the prefrontal (RNN) →striatum and striatum→DA weights. (e) Striatal inputs to DA units receiving reward 1 (red) or reward 2 (blue), calculated as striatum→DA weights times striatal activity. Shown for the second-to-last type 1 trial (top) and type 2 trial (bottom) of 4000 trials. We used the second-to-last trial so that seven time steps after reward were available to plot. (f) SP-encoding inputs to SPE units receiving cue 1 (magenta), cue 2 (light blue), reward 1 (red), or reward 2 (blue), calculated as SP→SPE weights times SP activity. Trials are the same as in (e). (g–l) The same analyses with excitation-dominant initialization (+0.2). Thick lines show means and thin lines or error bars show ±SEM, which is sometimes too small to see. (m–r) Correlations at trial 1000 in individual runs (crosses) for striatum↔DA (m,p), prefrontal(RNN)↔DA (n,q), and SP↔SPE (o,r) weights. In (m–o), the initial mean RNN weight varied from −0.2 to 0.2 in steps of 0.005. In (p–r), the initial balance was inhibition-dominant (−0.2) and the excitation added at each time step varied from 0 to 0.0001 in steps of 0.0001/80. There were 10 runs per value.

The learned activity patterns were reward-specific. Striatal inputs to the DA units (Fig. 2e) showed a ramping activation after cue 1 in the DA unit that receives reward 1 information. This occurred only in type 1 trials. Likewise, cue 2 evoked a ramp in the DA unit that receives reward 2 information, only in type 2 trials. Inputs to the SPE units (Fig. 2f) showed a similar pattern. The unit receiving reward 1 sensation showed phasic activation that predicted reward 1 in type 1 trials. The unit receiving reward 2 sensation did the same in type 2 trials. Together, these results show that parallel FAs allowed the model to achieve both meta-RL and predictive coding.

### Atypical excitation-dominant initialization

Under excitation-dominant initialization, prefrontal E/I balance stayed excitation-dominant, although it grew somewhat less excitatory in later trials (Fig. 2g). The striatum↔DA and SP↔SPE correlations both became negative (Fig. 2h,j). The prefrontal↔DA correlation stayed near zero (Fig. 2i). A heightened prefrontal E/I ratio therefore degraded the FAs and reversed them into anti-alignment for the striatum↔DA and SP↔SPE weights (The Supplementary text and Fig. S1 give an intuitive explanation of how heightened E/I ratio reverses FA).

Here, the model did not learn reward-specific values. Instead, it produced activation after reward rather than before it, a spurious value expectation (Fig. 2k). Activations that predict reward sensation were greatly reduced. Spurious sensory predictions, meaning activations after reward sensation, appeared instead (Fig. 2l). Degraded or reversed FAs under a heightened prefrontal E/I ratio thus impaired both meta-RL and predictive coding.

We next systematically varied the initial E/I balance, namely the mean RNN weight (Fig. 2m–o). Also, in a second set of runs, we started from inhibition dominance and varied the excitation added at each time step (Fig. 2p–r). Both panels show correlations at trial 1000 in individual runs. As initial excitation or added excitation increased, the striatum↔DA and SP↔SPE correlations switched from positive to negative abruptly, not gradually (panels m, p and o, r of these figures). This resembles a phase transition. Thus, in our model E/I balance is an order parameter for learning.

Impaired credit assignment and spurious predictions resemble the positive symptoms of schizophrenia e.g. delusions and hallucinations. The loss of reward-specific value anticipation could in turn account for the motivational deficits of negative symptoms^8^. The model therefore suggests that psychotic symptoms may arise as a phase transition caused by a shift in E/I balance. We next asked which neurodevelopmental conditions could trigger such a transition.

### Simulated schizophrenia: developmental changes in E/I balance and plasticity

The simulations above fixed the prefrontal E/I balance at initialization. However, prefrontal disinhibition (heightened E/I) is thought to emerge in adolescence^13^. It is linked to prefrontal maturation and to a switch in the effect of D2-type DA receptors on inhibitory fast-spiking neurons, from inhibition to excitation^49^. This switch is impaired in an animal model of schizophrenia^50^. As noted in the Introduction, the heightened plasticity of the developmental CP may also fail to subside normally in schizophrenia^31, 32^. We therefore varied the prefrontal E/I balance and the learning rates in sensory cortex and basal ganglia/midbrain over time.

The E/I balance started in an inhibition-dominated regime. After trial 2500, we shifted it toward an excitation-dominated regime by adding a fixed amount of excitation at every time step. For learning rates, we compared (1) normal CP closure with (2) lack of CP closure in sensory cortex and basal ganglia. The model contains three types of plastic weights (Fig. 3a): 1) weights for learning sensory/reward bases (SP→SPE and striatum→DA); 2) weights for learning sensory/reward predictions (prefrontal→SP and prefrontal→striatum); and 3) weights for learning state representation (prefrontal RNN recurrent weights). With normal CP closure, we assumed the sensory/reward base weights stabilized early. Their learning rates declined progressively from trial 1000 to 2000 (Fig. 3b). With lack of closure, these rates stayed high. In both conditions, the prediction and state-representation weights remained plastic.

**Figure 3.**
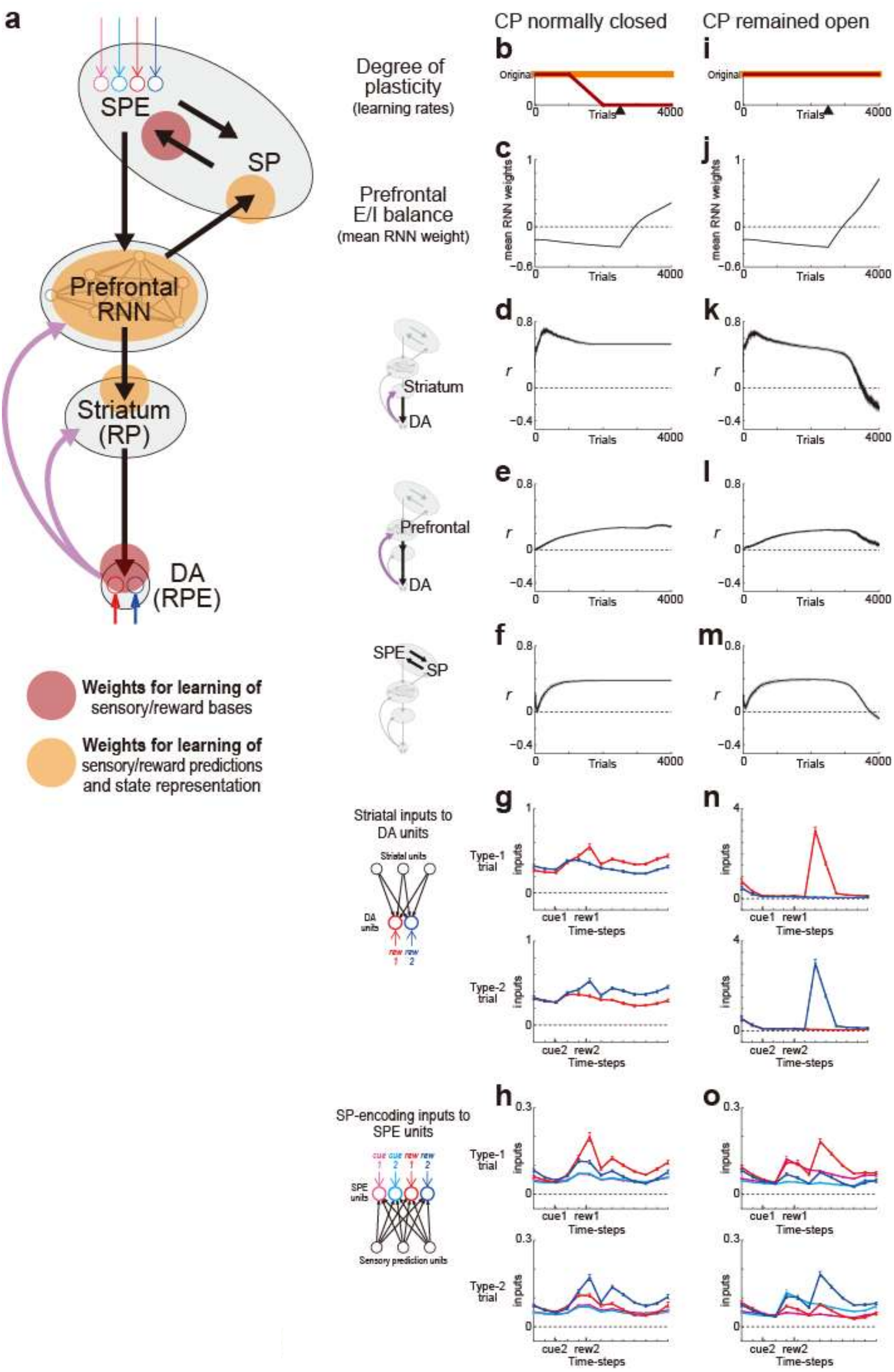
Simulated developmental changes in plasticity and prefrontal E/I balance. **(a)** Plastic weights in the model. Brown: sensory base (SP→SPE) and reward base (striatum→DA). Orange: sensory prediction (prefrontal→SP), reward prediction (prefrontal→striatum), and state representation (RNN recurrent weights). **(b–h)** Normal CP closure: learning rates for the sensory/reward bases fall early, and the prefrontal E/I ratio rises later. (b) Learning rates relative to initial values for SP→SPE and striatum→DA (brown, reduced) and for prefrontal→SP/striatum and RNN recurrent weights (orange, unchanged). The black triangle marks when the E/I ratio rose. (c–h) Model behavior, laid out as in Fig. 2a–f. **(i–o)** Lack of CP closure: learning rates for the sensory/reward bases stay high, as hypothesized in schizophrenia.

### Normal CP closure

The three correlations became positive and stayed positive after the E/I balance shifted toward excitation (Fig. 3d–f). Value-predicting and reward-sensation-predicting activations still formed to some extent (Fig. 3g,h). They were weaker than without heightened E/I (Fig. 2e,f), and some post-reward activation appeared. Thus, if CP plasticity closes normally, learning of reward and sensory prediction can be partly spared even when the prefrontal balance shifts toward excitation.

### Failed CP closure

Connectivity correlations first became positive but after the shift to an excitation-dominated regime, they degraded and the striatum↔DA and SP↔SPE correlations eventually turned negative (Fig. 3k–m). At trial 4000, striatal inputs to DA units showed almost no cue–reward ramp but strong activation after reward (Fig. 3n). Proper value anticipation was therefore lost entirely and replaced by spurious anticipation. Inputs to SPE units showed strong activation after reward or cue, indicating spurious predictions, although some activation preceding reward sensation remained (Fig. 3o). A late excitatory shift in prefrontal E/I balance, combined with failed CP closure, therefore largely disrupted learning of reward and sensory prediction by degrading and reversing the alignments.

Together, these results indicate that two factors combine to produce severe problems resembling both positive and negative symptoms. One is a heightened prefrontal E/I ratio. The other is aberrantly high plasticity for sensory/reward bases in sensory cortex and basal ganglia, caused by incomplete CP closure. A heightened prefrontal E/I ratio alone produces only milder effects.

### Simulated effects of medication

Most antipsychotics block DA D2-receptor signaling^51^. They typically improve positive symptoms, while negative symptoms are more resistant^52, 53^. Their effects on striatal DA are covered in the Discussion. Here, we consider that antipsychotics may act on both cortical E/I balance and CP-like hyper-plasticity or pruning. **E/I balance:** Antipsychotics could shift the balance toward inhibition, as supported by a recent meta-analysis (although underpowered)^12^. Mechanistically, they may block D2-mediated disinhibition of pyramidal cells^54^. **Plasticity:** Antipsychotics could also end heightened plasticity by modulating microglia^55^, reducing synaptic pruning^56^, and limiting spine-density loss^38^. This could partly explain the reported shift from cortical hyper-plasticity to hypo-plasticity as illness duration increases^32,42^. A recent study in healthy humans, rather than patients, found that an antipsychotic blocked exercise-induced E/I elevation and also weakened learning^57^, again supporting the proposed effects on E/I balance and plasticity.

We therefore assumed that antipsychotics restore prefrontal E/I balance toward inhibition and reduce learning rates for the sensory/reward base weights (SP→SPE and striatum→DA). To simulate schizophrenia, the E/I balance was elevated during trials 1001–2500, and the learning rates stayed high until trial 2500. After trial 2500, to simulate antipsychotic treatment, the E/I balance was lowered and the learning rates were reduced (Fig. 4a). In 2 of 100 runs, inputs to the DA units grew extremely large (>10) and were excluded from all analyses and figures.

**Figure 4.**
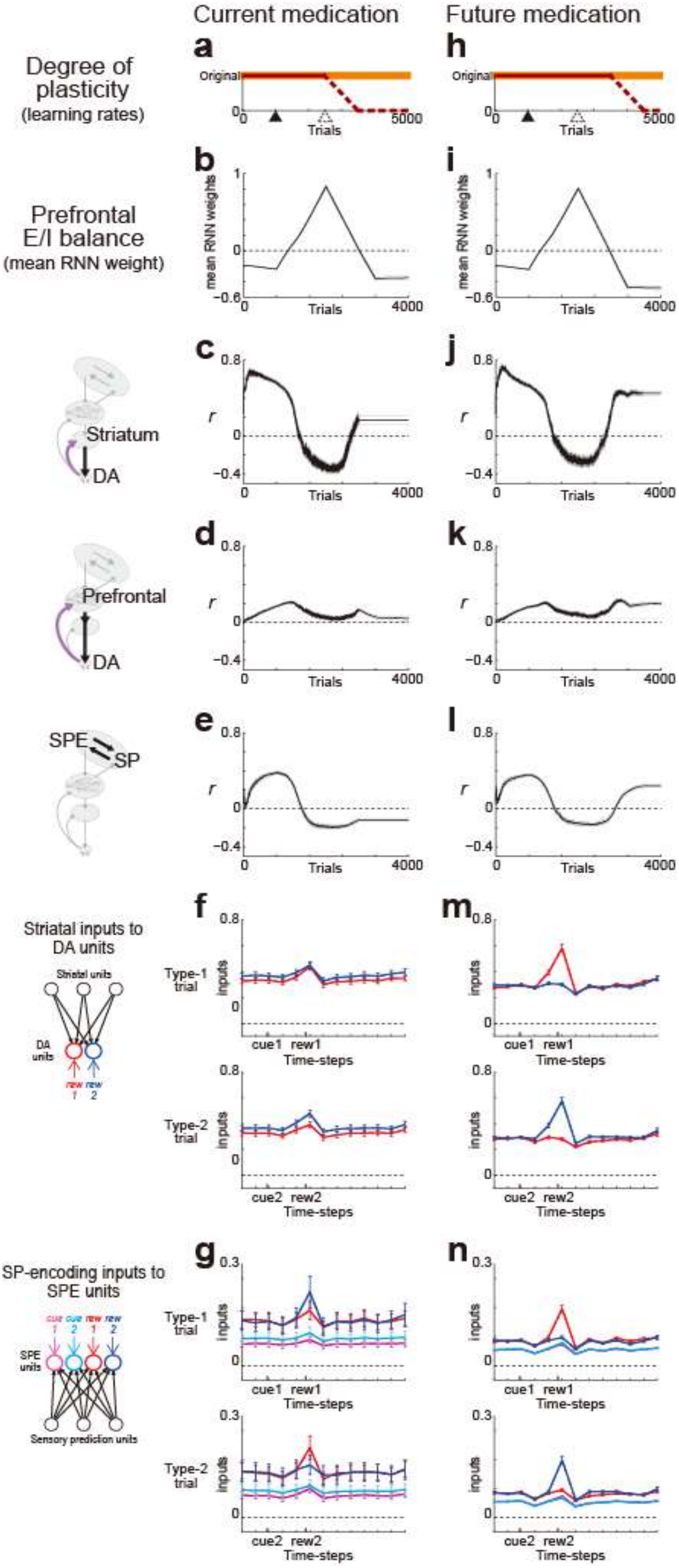
Simulated effects of medication. **(a–g)** Current antipsychotics. (a) Learning rates for the sensory/reward bases (SP→SPE and striatum→DA) stay high early, simulating schizophrenia, and are reduced later (brown dashed line), simulating antipsychotic action. The black triangle marks the rise in prefrontal E/I ratio. The white dashed triangle marks its lowering by medication. (b–g) Model behavior, laid out as in Fig. 2a–f. **(h–n)** Potential future medication, whose effect on reducing learning rates (brown dashed line) is delayed relative to its effect on lowering the E/I ratio (white dashed triangle).

The three correlations (Fig. 4c–e) first became positive, indicating that alignments formed. By trial 2500 they had degraded or reversed, as in the earlier schizophrenia simulations (Fig. 3i–o). After trial 2500 they moved back toward positive values, presumably reflecting the lowered E/I ratio. This recovery stalled before the correlations reached their original positive values, so alignments were not fully restored. We attribute this to the reduced learning rates for the sensory/reward bases.

At trial 5000, the spurious predictions (activation after reward) had disappeared from both striatal inputs to DA units (Fig. 4f) and SP-encoding inputs to SPE units (Fig. 4g), an improvement over the schizophrenia condition (Fig. 3n,o). However, reward-specific value anticipation (the cue–reward ramp) and reward-sensation prediction were still barely present. The striatum↔DA and SP↔SPE alignments were probably too weak. This would cause motivational impairment (cf. ref. 8) and could explain antipsychotic-resistant negative symptoms.

Based on Fig. 4a–g, we hypothesized that delaying the plasticity effect relative to the E/I effect might allow full restoration of alignments and of reward and sensory prediction. To test this, we delayed the reduction of the learning rates for the sensory/reward bases by 1000 trials. As expected, the three correlations (Fig. 4j–l) recovered almost fully to positive values after first degrading or reversing. At trial 5000, striatal inputs to DA units (Fig. 4m) and SP-encoding inputs to SPE units (Fig. 4n) again represented proper reward and sensory predictions. If a future drug could delay its effect on heightened plasticity relative to its effect on E/I balance, alignments could be fully restored and negative symptoms might improve.

## Discussion

In a biologically plausible integrated model, we have shown that parallel Feedback-Alignments (FAs) occur in the basal ganglia and sensory cortex to simultaneously achieve meta RL and predictive coding. Combining prefrontal cortex E/I elevation and open-ended Critical-Period (CP) plasticity for sensory/reward bases leads to a phase transition in learning dynamics, where these alignments are degraded/reversed. This in turn disrupts meta-RL and predictive-coding, resulting in motivational impairments and credit mis-assignment, respectively, reminiscent of negative and positive symptoms of schizophrenia. This further explains the limited effect of antipsychotics on negative symptoms and offers a possible solution.

### Impaired predictive coding and neurodevelopmental alterations in schizophrenia

Psychosis is often explained by weakened prediction/priors in predictive coding, but there are also apparently conflicting suggestions for their strengthening ^23, 24^. In our model, strong top-down input by heightened prefrontal E/I ratio could potentially strengthen prediction-encoding activity but is more likely to degrade proper prediction because learning of state representation in the prefrontal RNN is impaired. This could reconcile the apparent conflict in the previous suggestions. Meanwhile, what causes dysfunction in our model is not the strength or precision of the prediction *per se* but rather the degradation and reversal of alignments of connections. This is consistent with the suggested "reversal of adaptive plasticity" in schizophrenia ^32^, and future studies will explore whether and how it can also be related to network dysconnection ^22^, disorganization ^26^, or local/long-range connection imbalance ^58^.

We examined the effects of major neurodevelopmental alterations linked to schizophrenia – notably prefrontal E/I elevation and sustained plasticity in the sensory cortex and basal ganglia ^31^– and have shown that coupling these two factors leads to dysfunction of the entire system. This perspective could partly account for the heterogeneity of schizophrenia symptoms and time course ^52, 59^, as different timings of these two factors led to different consequences.

We explored the effects of prefrontal E/I elevation on the global network and revealed possible links to positive and negative symptoms. Instead, previous modeling studies ^60, 61^ examined its effects only on the dynamics of the prefrontal circuit itself, linking it to working memory/cognitive impairments. Importantly, E/I imbalance may occur throughout other cortices as well and has been suggested to relate to schizophrenia symptoms with distinct mechanisms ^23, 62–64^. Further, E/I imbalance and pruning dysregulation are also implicated in autism spectrum disorders ^65–67^. Region, timing, and/or directionality of alterations in E/I balance or pruning and resulting different changes in alignment might underlie different disorders ^32^ as well as different symptoms or illness stages ^68^.

Regarding plasticity, our previous modeling study ^8^ examined the effect of persistent plasticity in the basal ganglia/midbrain, which is conceivable given the reports of microglial activation there ^47, 69^. Here, we explored the richer suggestions for extended CP-related alterations ^31, 32^ in the cortex (especially the temporal/auditory and prefrontal cortices), such as altered expression of CP-related genes ^42^, microglia activation/dysregulation ^47, 48^, and spine/synapse/gray-matter-volume reduction ^36–39^, and how they can relate to schizophrenia symptoms. The potent effect of changing only the learning rates for sensory/reward bases in the present study may be contrasted in future studies that alter the learning rates for sensory/reward predictions and state representation or the sensory bottom-up weights and dopaminergic projection weights.

### Disturbance of the sense of agency in schizophrenia

A defining characteristic of schizophrenia/psychosis is the loss of agency or the inversion of self and other ^70, 71^, which can also potentially be explained by our model. What is presumably unique to the prefrontal cortex – which does not directly receive sensory inputs from thalamus while receiving the richest DA innervation among cortical areas – is that state representation (internal model of the world) is not initially given and only acquired there through learning based on RPE/SPE. While we modeled only the circuit involving the prefrontal cortex, the brain also has sensory/motor cortico-basal ganglia circuits, as well as hierarchical sensory/motor cortical circuits, which would also execute RL and predictive coding in parallel. In contrast to the prefrontal cortex, sensory/motor cortices may have *a priori* state representations formed by sensory/motor-encoding activities.

In schizophrenia, state representations in sensory/motor cortices and predictions based thereon may be largely spared, while prefrontal state representation and subsequent predictions would be disrupted as our results suggest. In the healthy condition, what can be predicted in the sensory/motor cortices can also be predicted in the prefrontal cortex. Therefore, the prefrontal cortex can readily attribute perception/action generated by the sensory/motor cortices as its own (self) perception/action. In contrast, in schizophrenia, predictions in sensory/motor cortices are dissociated from the prefrontal cortex. Hence, the prefrontal cortex can no longer identify perception/action generated by sensory/motor cortices as its own (i.e., self) and are instead attributed to someone (or something) else.

### Predictions, relation to other hypotheses, limitations, and perspectives

A novel prediction of the present model is that the sensory cortical SP→SPE and SPE→SP weights are aligned in the healthy condition and anti-aligned in schizophrenia. This could in principle be tested in model animals by examining the connectivity between the sensory cortical neurons encoding SP and those encoding SPE and examining their mutual interactions. How manipulations of prefrontal E/I balance and sensory cortical plasticity affect the anti-alignment could also be examined. As described in the Results, our model predicts that alignment can be fully restored not by simultaneous recovery of E/I balance and closure of plasticity but by manipulations with a time delay (E/I recovery followed by plasticity closure). A complementary direction is to relate the model to non-invasive measures of developing cognitive function. In preschool children, spontaneous eye-blink rate, which is suggested to be related to central DA activity, is associated with rule-switching performance and task-related right dorsolateral prefrontal activation ^72^. Although these associations do not establish a specific dopaminergic mechanism or identify the synaptic alignments proposed here, they motivate longitudinal studies combining physiological measures, prefrontal activity, and learning behavior in humans to constrain developmental circuit models derived from mouse studies.

Our model is based on the hypotheses that schizophrenia symptoms arise from abnormal neurodevelopmental processes and that antipsychotics exert their effects by normalizing them. An alternative hypothesis ^73, 74^ posits that symptoms are caused by excessive striatal DA which can be normalized by antipsychotics. The DA hypothesis attracted special attention because all licensed antipsychotic drugs affect DA receptors ^51^. However, in recent genome wide associations ^75^, the contribution of DA-related genes were not particularly noteworthy, while variant associations were enriched for genes implicated in neurodevelopmental disorders. The recent development and approval of antipsychotics that target cholinergic, rather than DA, receptors ^76^ also detract from a central role for DA abnormality in schizophrenia etiology. A recent integration ^14^ posits that neurodevelopmental alterations can secondarily cause excessive striatal DA and symptoms. In our model, prefrontal E/I elevation can potentially increase the time average of RPE, corresponding to the time average of DA ^8^. Whether neurodevelopmental and DA hypotheses can be integrated or correspond to different subtypes of schizophrenia will be of great interest.

One limitation of the present study is that incorporation of meta-RL and predictive coding is still at a proof-of-concept level. While our model could achieve gradual performance improvement as shown in previous meta-RL work ^3^ (Supplementary text and Fig. S2), the computational capability of our model is limited because cross-regional FAs cannot achieve full credit assignment of prefrontal recurrent weights, necessitating other biological mechanisms (e.g., ^77^). Regarding predictive coding, only the learning (Supplementary text and Fig. S3) but not the inference (including the sensory vs prior precisions) (c.f., ^17^), can be described with a coarse time-step, and how the assumed update rules are implemented remains elusive (see the Methods). Related to this, our model deals with information coded in the firing rate, while the E/I imbalance in schizophrenia may also be linked to alterations in synchronous/oscillatory activities underlying cognitive dysfunctions ^78, 79^. Also, hierarchical predictive coding in a deeper network, requiring additional mechanisms for FA to functionally operate ^80, 81^, as well as predictive coding of actions (active inference), remain to be incorporated in future elaborations.

Our model’s description of psychosis as a phase transition is notably distinct from a previous description of hallucinations along a continuum from normal perception ^24^. Nonetheless, we would emphasize that such a transition can occur in everyone, for example when suffering from severe toxic stress that might cause E/I imbalance and re-opening of CP plasticity. Finally, characterizing psychosis as a phase transition in learning dynamics may offer a novel early warning signal using dynamical systems theory-based approaches to take intervention actions ^82^.

## Methods

### Outline of the neural circuit model

We constructed a model of the neural circuit encompassing the prefrontal cortex, sensory cortex, basal ganglia, and midbrain DA neurons by extending a series of previous models (Fig. 1a). Specifically, the classical model of cortico-basal ganglia-DA circuits (Fig. 1a(i)) assumes that states are represented in the cortex, and their values are learned in the cortico-striatal weights through plasticity depending on RPE-encoding DA ^5, 6^. This classical model was extended in two ways. First, encoding of one-dimensional RPE by uniform DA activity was replaced with multi-dimensional RPE encoding by heterogenous DA neurons ^28^ (Fig. 1a(ii)) (see also ^83^ for a model with similar structure for action learning). In this model, learning was achieved through Feedback-Alignment (FA) between the striatum and the DA neurons. Second, instead of assuming certain fixed cortical state representations in the classical models, learning of state representation in the prefrontal RNN by RPE-encoding DA was considered (Fig. 1a(iii)), using Back-Propagation-Through-Time algorithm ^4^ or through FA between the prefrontal cortex and the DA neurons ^7^. These two models were then integrated into a single model (Fig. 1a(iv)), which learns reward-specific values through double FAs between the cortex/striatum and the DA neurons ^8^.

In the present work, we developed a model that incorporated a sensory cortical predictive coding circuity into this last previous model. This previous model ^8^ assumed uni-directional inputs from the sensory units to the prefrontal RNN. We replaced this part with interacting prefrontal RNN and sensory cortex, which consists of the sensory-prediction (SP) units and the sensory-prediction-error (SPE) units. The SP units receive top-down inputs from the prefrontal RNN. The SPE units compute SPE by subtracting the sensory prediction, encoded by the inputs from the SP units, from the external sensory inputs. The SPE units train the SP units, and send bottom-up inputs to the prefrontal RNN. In the new model with this replacement (Fig. 1a(v), Fig. 1b), the prefrontal → SP ↔ SPE → prefrontal circuit entails a similar architecture to the prefrontal → striatum (reward prediction) ↔ DA (RPE) → prefrontal circuit, except for two noticeable differences: 1) RPE is the three-term temporal-difference (TD)-type, as has been suggested ^5, 6^, whereas SPE is a simpler two-term (i.e., actual minus predicted) error, and 2) RPE, but not SPE, affects the update of RNN recurrent weights, since DA has been suggested to modulate plasticity as the "third factor". We assumed that the RNN→SP and SP→SPE, as well as RNN→striatum and striatum→DA, weights are plastic, i.e., updated depending on SPE or RPE, whereas the SPE→SP and SPE→RNN, as well as DA→striatum and DA→RNN, weights are randomly (heterogeneously) fixed.

As in preceding models ^7, 8^, we assumed that each unit represents a population of neurons, and single time-step corresponds to several hundreds of milliseconds, which are in a similar range to the time scales of certain types of short-term synaptic plasticity ^84–86^, the behavioral time-scale synaptic plasticity ^87, 88^, and the temporal-difference(TD) computation in the circuit upstream of DA neurons ^89^. Predictive coding consists of sensory inference (perception) in each single experience/trial and update (learning) of prediction/prior across experiences/trials ^17^, but because sensory inference would be achieved within the presumed time-step of our model (several hundreds of milliseconds), we considered only the prediction/prior update part in our model.

In the Results, we examined a simple situation where the agent learned a single set of cue-reward associations, while meta learning refers to gradual learning across the changes in the associations ^2, 3^. We showed that such meta learning takes place in our model by simulating a variant task with changes in the associations in the Supplementary Materials (Supplementary text and Fig. S2). Also, regarding predictive coding, in the Results, prediction of reward sensation was formed in our model, but prediction of cue was not formed because two cues were presented with equal probabilities and the inter-trial-intervals were random. We showed that our model could also achieve prediction of cue if cue is predictable in the Supplementary Materials (Supplementary text and Fig. S3). In addition, while our model assumed that DA encodes multi-dimensional RPE based on learned state representation, recent studies ^90, 91^ showed that DA axonal activation or released DA in rodent medial (pre)frontal cortex exhibited patterns that were not typically expected for RPE. We showed that our model could be reconciled with these experimental results in the Supplementary Materials (Supplementary text and Fig. S4).

### Details of the neural circuit model (1): activities of the neural units

The SPE units receive the external sensory inputs, ***o***(*t*) = (*o_h_*(*t*)) (*h* = 1, …, 4), which encoded the presence of a cue or a reward at time-step *t*. Specifically, when Cue 1 or Cue 2 was presented, *o*_1_(*t*) or *o*_2_(*t*) was 1, respectively, and when Rew 1 or Rew 2 was obtained, *o*_3_(*t*) or *o*_4_(*t*) was 1, respectively; otherwise *o_h_*(*t*) was 0. The SPE units’ activities, ***e***(*t*) = (*e_h_*(*t*)) (*h* = 1, .., 4), encoded SPE by subtracting SP, encoded by the inputs from the SP units, from the external sensory inputs (each *e_h_* received external input exclusively from *o_h_*):

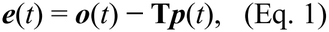

where ***p***(*t*) = (*p_g_*(*t*)) (*g* = 1, .., 10) were the SP units’ activities and **T** = (*T_hg_*) was the SP→SPE weights from *p_g_* to *e_h_*.

The SP units’ activities ***p***(*t*) were determined by:

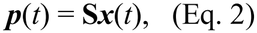

where ***x***(*t*) = (*x_j_*(*t*)) (*j* = 1, .., 40) were the prefrontal RNN units’ activities, and **S** = (*S_gj_*) was the top-down weight from *x_j_* to *p_g_*. As such, the SP units receive inputs from the prefrontal units and send inhibition to the SPE units, and potentially correspond to layer 1 inhibitory interneurons, whose subpopulation was shown to play a key role in CP plasticity ^92^. Alternatively, the SP unit might correspond to a combination of pyramidal cells, which receive top-down inputs in the apical dendrite, and inhibitory interneurons activated by the pyramidal cells. However, there exist many cell types and complex microcircuitry, and exact way of implementation remains open.

The prefrontal RNN units’ activities ***x***(*t*) were determined by their own activities and the SPE units’ activities at the previous time-step:

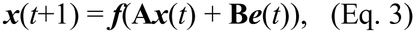

where **A** = (*A_ij_*) was the recurrent weight from *x_j_* to *x_i_* and **B** = (*B_ih_*) was the bottom-up weight from *e_h_* to *x_i_*. *f*(*z*) = 1/(1 + exp(−*z*)) was a sigmoidal function describing the neuronal input-output relation.

The striatal units, ***y***(*t*) = (*y_k_*(*t*)) (*k* = 1, …, 10), were determined by:

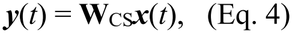

where **W**_CS_ = (*W*^CS^*_ki_*) was the prefrontal-striatum weight from *x_i_* to *y_k_*.

The DA units’ activities, ***δ***(*t*) = (*δ_ℓ_*(*t*)) (*ℓ* = 1, 2), encoded the multi-dimensional TD-RPE:

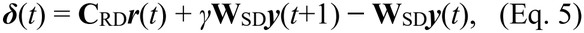

where ***r***(*t*) = (*r_m_*(*t*)) (*m* = 1, 2) encoded the rewards: when Rew 1 or Rew 2 was obtained, *r*_1_(*t*) or *r*_2_(*t*) was 1, respectively, and otherwise *r_m_*(*t*) = 0. **C**_RD_ = (*C*^RD^_ℓ*m*_) was the reward-DA weight from *r_m_* to *d_ℓ_*, and was fixed to *C*^RD^_11_ = *C*^RD^_22_ = 1 and *C*^RD^_12_ = *C*^RD^_21_ = 0, i.e., DA unit 1 received input exclusively from Rew 1, and DA unit 2 received input exclusively from Rew 2. **W**_SD_ = (*W*^SD^_ℓ*k*_) was the striatum-DA weight from *y_k_* to *δ_ℓ_*. *γ* was the time discount factor, and was set to 0.8. The temporal-difference (TD) computation in the circuit upstream of DA neurons was recently suggested ^89^, but exact mechanism remains open.

### Details of the neural circuit model (2): update rules

The sensory cortical weight **T** = (*T_hg_*) from the SP units *p_g_* to the SPE units *e_h_* was initialized to 0 and updated according to a Hebbian-type rule:

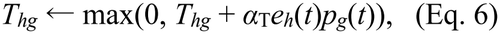

where max(*z*_1_, *z*_2_) returned the larger one of *z*_1_ and *z*_2_ to constrain *T_hg_* to be non-negative. *α*_T_ was the learning rate, and was set to 0.03 in the simulations without changes in the learning rates.

The top-down weight **S** = (*S_gj_*) from the prefrontal RNN *x_i_* to the SP units *p_g_* was initialized to 0 and updated according to:

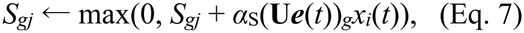

where the max operation constrained *S_gj_* to be non-negative. **U** = (*U_gh_*) was the fixed weight from the SPE units to the SP units (set to a pseudo uniform random number on [0 1]), and (**U*e***(*t*))*_g_* indicates the *g*-th element of **U*e***(*t*). *α*_S_ was the learning rate, and was set to 0.03. This update rule does not depend on the post-synaptic activity of the SP unit (*p_g_*(*t*)) and so is not Hebbian but instead depends on the coactivity of inputs. It could be similar to the plasticity rule for synapses on the apical dendrites of pyramidal cells ^93^. However, exactly how this plasticity rule can be implemented remains open.

The striatum-DA weight **W**_SD_ = (*W*^SD^*_ℓk_*) was initialized to 0 and updated depending on the activities of the striatal and DA units:

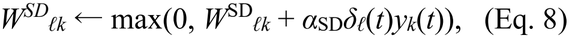

where the max operation constrained *W^SD^_ℓk_* to be non-negative. *α*_SD_ was the learning rate, and was set to 0.03 in the simulations without changes in the learning rates.

The prefrontal(RNN)-striatum weight **W**_CS_ = (*W*^CS^*_ki_*) was initialized to 0 and updated depending on the activities of the RNN and DA units:

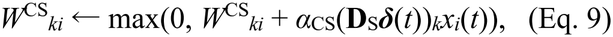

where the max operation constrained *W*^CS^*_ki_* to be non-negative. **D**_S_ = (*D*^S^*_k_*_ℓ_) was the fixed DA-striatum weight (set to a pseudo uniform random number on [0 1]), and (**D**_S_***δ***(*t*))*_k_* indicates the *k*-th element of **D**_S_***δ***(*t*). *α*_CS_ was the learning rate and was set to 0.03.

The recurrent weight in the prefrontal RNN, **A** = (*A_ij_*), and the bottom-up weight from the SPE units to the RNN units, **B** = (*B_ih_*), were initialized to pseudo standard normal random numbers plus an offset, which was referred to as the initial mean RNN weight and set to −0.2 (inhibition-dominant initialization) or 0.2 (excitation-dominant initialization) or systematically varied from −0.2 to 0.2 by 0.005 (for Fig. 2m-o). While **B** was assumed to be fixed, **A** was updated at every time-step as:

(when *x_i_*(*t*) ≤ 0.5)

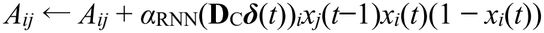

(when *x_i_*(*t*) > 0.5)

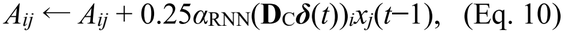

where **D**_C_ = (*D*^C^*_iℓ_*) was the fixed DA-cortex(RNN) weight (set to a pseudo uniform random number on [0 1]), and (**D**_C_***δ***(*t*))*_i_* indicates the *i*-th element of **D**_C_***δ***(*t*). *α*_RNN_ was the learning rate, and was set to 0.1. Similarly to the ancestor models ^7, 8^, the dependence on *x_i_*(*t*) (i.e., post-synaptic activity) was modified from the non-monotonic dependence (i.e., *x_i_*(*t*)(1 − *x_i_*(*t*)) for arbitrary *x_i_*(*t*)) derived from gradient-descent calculation so as to be monotonic + saturation that would be more bio-plausible.

### Simulated behavioral tasks

We simulated a multiple cue-reward associations task (Fig. 1c), with two cues, Cue1 and Cue2, and two rewards, Rew1 and Rew2. There were two trial types, type-1 and type-2 trials, which were randomly intermingled with equal probabilities. In type-1 trials, Cue1 was presented and then Rew1 was obtained three time-steps later, whereas in type-2 trials, Cue2 was presented and then Rew2 was obtained three time-steps later. The cue or reward time-step indicated in the figures was defined to be the time-step when the RNN received the cue or reward observation, respectively: if *o*_1_(*t*) or *o*_2_(*t*) = 1 at time *t*, *t* + 1 was defined to be a cue time-step, and if *o*_3_(*t*) or *o*_4_(*t*) = 1 at time *t*, *t* + 1 was defined to be a reward time-step. Inter-trial interval (ITI) was set to 4, 5, 6, or 7 time-steps with equal probabilities.

In the Supplementary Materials, we simulated three variations of the task. In the first variant (Fig. S2A), there were three cues, two of which were respectively associated with two rewards while the remaining cue was not associated with any reward, and the cue-reward associations were pseudo-randomly changed every 400 trials. The second variant (Fig. S3A) consisted of type 1 trials (cue 1 was followed by reward 1) and type 2 trials (cue 2 was followed by reward 2), as in the original task, but the probabilities of type 1 and type 2 trials were changed to 75% and 25%, respectively, and ITI was fixed to be five time-steps. The third variant (Fig. S4A) was the same as the original task, except that reward was probabilistically (pseud-randomly) given in 2 out of 3 trials.

### Changes in the E/I balance and the learning rates

To simulate the alterations in the prefrontal E/I balance and the heightened plasticity in the sensory cortex and the basal ganglia/midbrain and also the effects of antipsychotics on them, we changed the RNN E/I balance and the learning rates for the relevant weights in some simulations.

As for the E/I balance, from 2501-st to 4000-th trials in Fig. 3 and from 1001-st to 2500-th trials in Fig. 4, 0.0001 was added to each of *A_ij_* (recurrent weight in the prefrontal RNN) and *B_ih_* (bottom-up weight from the SPE units to the RNN units) at every time-step to simulate an increase in the E/I ratio. Also, from 2501-st to 4000-th trials in Fig. 4, −0.0001 was added to each of *A_ij_* and *B_ih_* at every time-step to simulate a decrease in the E/I ratio.

Regarding the learning rates, *α*_T_ (learning rate for the sensory cortical SP→SPE weights) and *α*_SD_ (learning rate for the weights from the striatal units to the DA units) were 0.03 until 1000-th trial, and linearly decreased from 0.03 to 0 from 1001-st trial to 2000-th trial, and thereafter remained to be 0 in Fig. 3b-h. In Fig. 4, *α*_T_ and *α*_SD_ were 0.03 until 2500-th (Fig. 4a-g) or 3500-th (Fig. 4h-n) trial, and linearly decreased from 0.03 to 0 from 2501-st to 3500-th (Fig. 4a-g) or from 3501-st to 4500-th (Fig. 4h-n) trial, and thereafter remained to be 0.

### Simulation, analyses, and plotting

For each model and each condition, we conducted 100 simulations, 10 simulations (for Fig. 2m-o where the number of simulations was intentionally limited so that the results of individual simulations were not much overlapped), or 1000 simulations (for Fig. S2Bg,Cg) with different pseudo-random numbers using MATLAB, and pseudo-random numbers were implemented by using rand, randn, and randperm functions.

We evaluated the alignments of the striatum-DA weights to the DA-striatum weights, the prefrontal(RNN)-striatum-DA weights to the DA-prefrontal(RNN) weights, and the sensory cortical SP→SPE weights to the SPE→SP weights by the correlation coefficient (calculated using corrcoef function of MATLAB) between the elements of **W**_SD_ and the elements of **D**_S_, the elements of **W**_SD_**W**_CS_ and the elements of **D**_C_, and the elements of **T** and the elements of **U**, respectively, at every trial. The prefrontal (RNN) E/I balance was evaluated by the mean of the weights onto the RNN units (the recurrent weights *A_ij_* and the bottom-up weights from the SPE units *B_ih_*), denoted as the mean RNN weights.

Standard error of the mean (SEM) shown in the figures was approximated by SD (standard deviation)/√*N* (number of samples). In the figures for the correlation coefficients, mean RNN weights, and SPEs, when the data contained ’NaN’ (Not a Number in MATLAB), the mean and SEM were calculated after omitting those ’NaN’ (i.e., over the remaining data).

### Code availability

The codes for simulations and analyses will be available at GitHub upon publication of this article in a journal.

## Supplementary Materials

### Supplementary text

Here we provide intuitive explanations of the Back-Propagation (BP) algorithm, Feedback-Alignment (FA), and why FA is reversed into anti-alignment by the elevation of the E/I ratio of the upstream nodes. Subsequently, we show the results of three lines of additional examinations, which support the validity of our model.

### Mechanisms of Feedback-Alignment and its reversal by upstream heightened E/I ratio

We have shown that Feedback-Alignments (FAs) occur in both the basal ganglia and sensory cortex and both are reversed by prefrontal heightened E/I ratio if plasticity for sensory/reward bases remains heightened. Here we provide an intuitive mechanistic explanation for why FA occurs, and is reversed by upstream heighted E/I, after first explaining Back-Propagation and Feedback-Alignment.

Consider to learn an input-output transformation by updating the weights of the network to minimize the output-error averaged across inputs (Fig. S1A). Back-Propagation (BP) (Fig. S1B) is the gold standard algorithm. Assume *w*_11_ > *w*_12_ due to initial randomness and/or previous learning (Fig. S1Ba), and assume that when an input pattern is entered (Fig. S1Bb), the current output *y*_1_ is smaller than the correct output and positive output-error *e*_1_=*y*_1_^correct^−*y*_1_>0 is generated. To make *y*_1_ larger (i.e., closer to the correct output), because *h*_1_ has a stronger influence on *y*_1_ than *h*_2_ (since *w*_11_ > *w*_12_), strengthening the upstream weights to *h*_1_ more than the weights to *h*_2_ (Fig. S1Bc) should be efficient/effective. Hence, if *w*_11_ > *w*_12_, it is reasonable to set the *error-feedback weight* (weight for upstream-update by the error) to *h*_1_ stronger than the error-feedback weight to *h*_2_, i.e., *ω*_11_ > *ω*_21_, in particular, set (*ω*_11_,*ω*_21_) equal to (*w*_11_,*w*_12_); this is BP with "weight transport/symmetry". However, this weight transport/symmetry has been argued to be difficult to biologically implement.

Feedback-Alignment (FA) ^9^ is a biological alternative to BP. Assume that there exists, from the beginning, a stronger error-feedback from *y*_1_ to *h*_1_ than to *h*_2_ (i.e., *ω*_11_ > *ω*_21_) due to *fixed* randomness (heterogeneity) (Fig. S1Ca), and assume that when an input pattern is entered (Fig. S1Cb), the current output *y*_1_ is smaller than the correct output, and positive output-error *e*_1_=*y*_1_^correct^−*y*_1_>0 is generated and fed back through *ω*_11_ and *ω*_21_. Because *ω*_11_ > *ω*_21_, the upstream weights to *h*_1_ are more strengthened than the upstream weights to *h*_2_ (Fig. S1Cc). When the same input pattern is entered again (Fig. S1Cd), because the upstream weights to *h*_1_ have been more strengthened than the weights to *h*_2_, *h*_1_ becomes more active than *h*_2_. Therefore, according to Hebbian plasticity, *w*_11_ is more strengthened than *w*_12_ (Fig. S1Ce). Hence, if *ω*_11_ > *ω*_21_, plasticity autonomously achieves *w*_11_ > *w*_12_ (i.e., weight symmetry is approximately realized by virtue of Hebbian plasticity (c.f., ^81^), and thereby efficient learning comparable to BP can be achieved). This is FA.

Let us now see how upstream heightened E/I ratio reverses this FA. First, positive output-error generated upon receiving an input pattern (Fig. S1Cb) potentiates the upstream weights to *h*_1_ more than the weights to *h*_2_ (Fig. S1Cf), as in the case of normal FA. But then, because of the heightened E/I ratio, the activities of the upstream neurons aberrantly persist after the input pattern disappears (for tens of seconds or minutes even though the same pattern is not yet entered again, in particular if the upstream neurons constitute an RNN as in our model) (Fig. S1Cf-h) and come to activate *h*_1_ more than *h*_2_ (Fig. S1Cg) because the upstream weights to *h*_1_ have just been more strengthened by the positive output error (Fig. S1Cf). The correct output should now be 0 (because the input pattern already disappeared and is not yet re-entered) and so negative output-error *e*_1_<0 is generated (Fig. S1Cg). Then, according to Hebbian plasticity, *w*_11_ is more *weakened* than *w*_12_, causing anti-alignment (Fig. S1Ch).

### The model’s ability to achieve meta learning

In the simulations shown in the Results, the agent was assumed to continuously learn the same cue-reward associations over a large number of trials. In real environments for humans/animals, cue-reward associations would occasionally change, and every time new associations need to be learned while meta learning is expected to take place in a slower time scale across the changes in the associations ^2, 3^. In order to test whether such meta learning takes place in our model, we simulated a variant task (Fig. S2A). In this variant task, there were three cues, two of which were respectively associated with two rewards while the remaining cue was not associated with any reward, and the cue-reward associations were pseudo-randomly changed at every session consisting of 400 trials.

In the case with inhibition-dominant initialization of the RNN weights (Fig. S2B), the E/I balance became slightly further inhibitory (Fig. S2Ba). The correlations between the striatum→DA and DA→striatum, prefrontal→DA and DA→prefrontal, and SP→SPE and SPE→SP weights (Fig. S2Bb-d) became all positive. Crucially, the positive prefrontal↔DA and SP↔SPE correlations were gradually developed across the changes in the associations, albeit showing a transient slight decrease at the timings of change in the associations, indicating that gradual meta learning across the changes in the cue-reward associations took place. Such meta learning was impaired when the update of RNN recurrent weights was omitted (i.e., when the RNN remained to be untrained) (Fig. S2Cb,d). The striatal inputs to the DA units (Fig. S2Be) and the SP-encoding inputs to the SPE units (Fig. S2Bf) developed the predictions of reward and reward sensation, respectively, similarly to the case of the original task (Fig. 2Ae,f) but to smaller extents, reflecting the nature of the variant task that there was a cue associated with no reward and cue-reward associations need to be re-learned every 400 trials. But again crucially, the difference between the input to the DA unit corresponding to cued reward and the input to the DA unit corresponding to uncued reward at the reward timing in rewarded trials grew more prominently in later sessions (Fig. S2Bg), indicating the occurrence of meta learning.

By contrast, in the case with excitation-dominant initialization of the RNN weights (Fig. S2D), the E/I balance remained excitation-dominant (Fig. S2Da), and the prefrontal↔DA and SP↔SPE correlations became negative (Fig. S2Db,d) and the striatum↔DA correlation remained around 0 (Fig. S2Dc). Looking at the striatal inputs to the DA units and the SP-encoding inputs to the SPE units (Fig. S2De,f), proper predictions were not developed while spurious predictions were generated. These results indicate that prefrontal inhibition-dominance is required also for meta learning.

### The model’s ability to make sensory predictions

Looking at the SP-encoding inputs to the SPE units in the case of inhibition-dominant initialization shown in the Results (Fig. 2f), while sensory prediction of reward was formed, sensory prediction of cue was not formed. This is considered to be because the two trial types were randomly intermingled with equal probabilities and also the length of inter-trial-interval was randomly varied and therefore it was not possible to predict the next cue in the examined task. If cue is predictable, it is expected that the predictive-coding circuity of the model can acquire not only the prediction of reward sensation but also the prediction of cue. In order to test this, we simulated a variant task (Fig. S3A), in which the probabilities of type 1 and type 2 trials were changed to 75% and 25%, respectively, and inter-trial-interval was fixed to be five time-steps.

In the case with inhibition-dominant initialization of the RNN weights (Fig. S3B), the E/I balance and the correlations between the striatum→DA and DA→striatum, prefrontal→DA and DA→prefrontal, and SP→SPE and SPE→SP weights (Fig. S3Ba-d) behaved largely similarly to the case of the original task (Fig. 3c-f). The striatal inputs to the DA units exhibited a ramp from the corresponding cue to reward, indicating proper formation of reward-specific value (Fig. S3Be). Also, there was a larger tonic input to the reward 1-corresponding DA unit than to the reward 2-corresponding unit, reflecting the higher probability (and thus higher cumulative expected value) of type 1 trials. As for SP-encoding inputs to the SPE units (Fig. S3Bf), there were phasic increases in the inputs to the reward-corresponding SPE units upon corresponding rewards. Also, there was a phasic increase in the input to the cue 1-corresponding SPE unit, albeit small, upon cue of both types of trials, reflecting the higher probability of type 1 trials. Looking at the SPEs (Fig. S3Bg), there were across-trial decreases in the SPE for both rewards, and also, albeit small, for cue 1. These indicate that the model acquired the prediction of the frequent cue, as well as of reward sensation, and could thus achieve the basic predictive coding.

By contrast, in the case with excitation-dominant initialization of the RNN weights (Fig. S3C), the prefrontal↔DA and SP↔SPE correlations became negative (Fig. S3Cb,d) and the striatum↔DA correlation remained around 0 (Fig. S3Cc), and proper predictions were not made and spurious predictions were made (Fig. S3Ce,f), indicating that prefrontal inhibition-dominance is required also for predictive coding.

### The model’s consistency with experimental results suggesting no RPE encoding of prefrontal DA

There was another point that we wanted to validate about the model’s behavior. While our model assumed that DA encodes multi-dimensional RPE based on learned state representation, recent studies ^90, 91^ showed that DA axonal activation or released DA in rodent medial (pre)frontal cortex (MFC) exhibited patterns that were not typically expected for RPE, such as similar responses to expected vs unexpected outcome, absence of negative response to omission of expected reward, and only a small response to reward-predicting cue. We conjectured that these could be explained if learning of state representation in MFC takes a long time and typical RPE-like pattern does not appear until the learning fairly progresses while striatal DA may exhibit typical RPE computed based on externally-defined fixed state representation in other cortical regions. To test this conjecture, we simulated another variation of the original task (Fig. S4A), in which reward was probabilistically given in 2 out of 3 trials, by the model with inhibition-dominant initialization of the RNN weights.

As we conjectured, at around 500-th trial (Fig. S4Be, top), the response of the DA unit to reward (corresponding to that DA unit) was not much reduced from the size of reward, 1, which was the presumed RPE magnitude for unexpected reward, and the response to reward omission was only slightly negative, and also no positive response appeared upon cue. Across a large number of trials, the DA responses gradually exhibited typical RPE-like features, but negative response to reward omission was still limited at around 1000-th trial (Fig. S4Be, second top) and cue-response was still only marginally positive even at around 16000-th trial (Fig. S4Be, bottom). These results can be in line with the recent experimental results ^90, 91^, and therefore our assumption that prefrontal DA encodes RPE is not necessarily contradictory to these recent experimental results.

## Author contributions

KM designed and performed the research with suggestions from TKH and AK. KM wrote the first draft, and all authors edited the draft.

## Acknowledgements

KM was supported by Grants-in-Aid for Scientific Research 25H02594 and 23K27985 from Japan Society for the Promotion of Science (JSPS). The authors thank Dr. Misako Fujino and Dr. Shuhei Hara for discussion.

---

**Figure S1.**
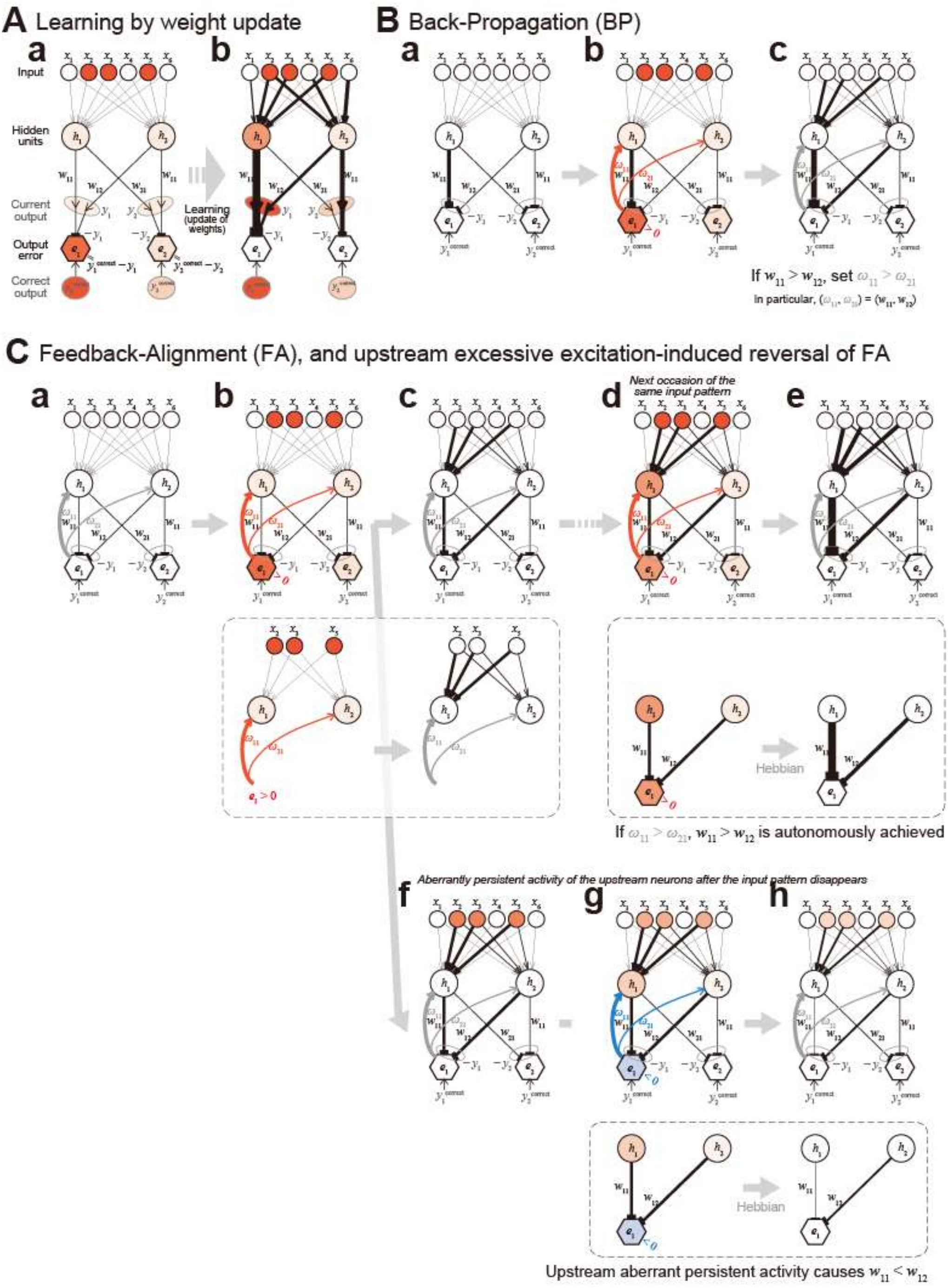
Schematic explanations of Feedback-Alignment (FA) and its reversal by upstream heightened E/I ratio. **(A)** Learning input-output transformation by weight updating. The output-error units receive the current-output-encoding feedforward inputs with negative (inhibitory) weights (depicted by rectangles) and also receive the correct-output-encoding inputs with positive weights, thereby calculating/encoding the output errors. **(B)** Back-Propagation (BP). **(a)** Assume *w*_11_>*w*_12_ due to initial randomness and/or previous learning. **(b,c)** Receiving an input pattern, the current output *y*_1_ is smaller than the correct output and positive output-error *e*_1_=*y*_1_^correct^−*y*_1_>0 is generated. To make *y*_1_ larger, because *h*_1_ has a stronger influence on *y*_1_ than *h*_2_ (since *w*_11_>*w*_12_), it should be efficient/effective to strengthen the upstream weights to *h*_1_ more than the weights to *h*_2_, i.e., set the *error-feedback weight* to *h*_1_ (*ω*_11_) stronger than the weight to *h*_2_ (*ω*_21_), in particular, set (*ω*_11_, *ω*_21_) equal to (*w*_11_, *w*_12_); this is BP with "weight transport/symmetry". **(C)** FA (a-e) and its reversal by upstream heightened E/I ratio (f-h). **(a)** Assume a stronger error-feedback from *y*_1_ to *h*_1_ than to *h*_2_ (i.e., *ω*_11_>*ω*_21_) from the beginning due to *fixed* randomness. **(b)** Receiving an input pattern, positive output-error *e*_1_=*y*_1_^correct^−*y*_1_>0 is generated and fed back through *ω*_11_ and *ω*_21_. **(c)** Because *ω*_11_>*ω*_21_, the upstream weights to *h*_1_ are more strengthened than the upstream weights to *h*_2_. **(d)** Receiving the same input pattern again, *h*_1_ becomes more active than *h*_2_ because of the more strengthened upstream weights. **(e)** According to Hebbian plasticity, *w*_11_ is more strengthened than *w*_12_. Hence, if *ω*_11_>*ω*_21_, plasticity autonomously achieves *w*_11_>*w*_12_; this is FA. **(f-h)** Due to heightened E/I ratio, the upstream neurons aberrantly persist activity after the input pattern disappears, and come to activate *h*_1_ more than *h*_2_ (g) because the weights to *h*_1_ have just been more strengthened than the weights to *h*_2_ (f). Since correct output is now 0 because the input pattern has disappeared and is not yet re-entered, negative output-error *e*_1_<0 is generated (g). Then, according to Hebbian plasticity, *w*_11_ is more *weakened* than *w*_12_ (h), resulting in anti-alignment.

**Figure S2.**
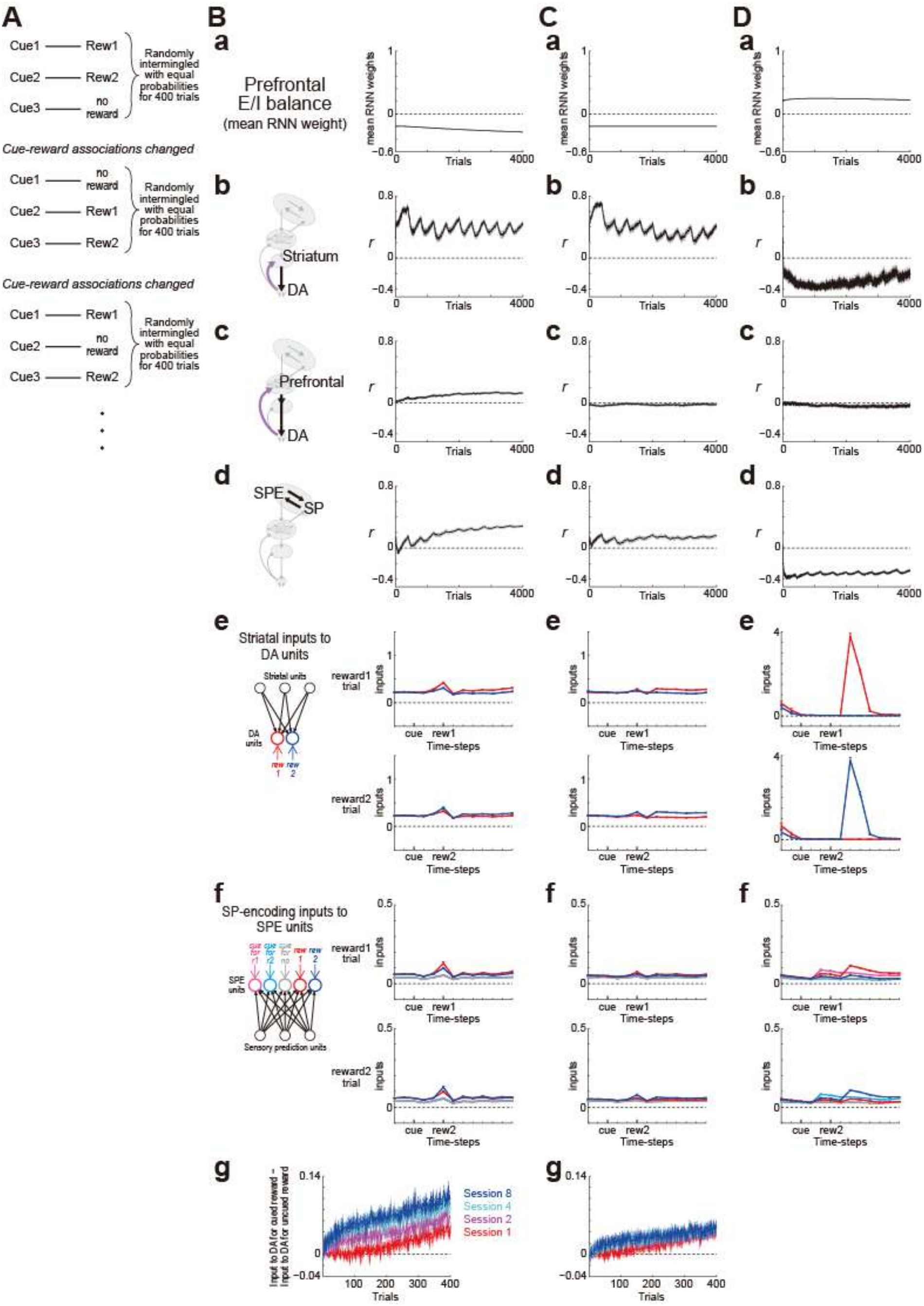
Model’s behavior in a variant task, in which there were three cues and two of them were respectively associated with two rewards while the remaining one was not associated with any reward, and the cue-reward associations were pseudo-randomly changed every 400 trials. **(A)** The variant task (an example). **(B,C)** Behavior of the model with inhibition-dominant initialization of the RNN weights, with (B) or without (C) update of RNN recurrent weights. Configurations are the same as those in Fig. 2a-f except for the followings. (e,f) Results for trials with reward 1 or reward 2. (f) SP-encoding inputs to the SPE units corresponding to the cues associated with reward 1, reward 2, and no reward. (g) Across-trial development of the difference between the input to the DA unit corresponding to cued reward and the input to the DA unit corresponding to uncued reward at the reward timing in rewarded trials in session 1, 2, 4, or 8. Mean ± SEM across a subset of in total 1000 (rather than 100) simulations in which reward was given at a given trial. **(D)** Behavior of the model with excitation-dominant initialization of the RNN weights.

**Figure S3.**
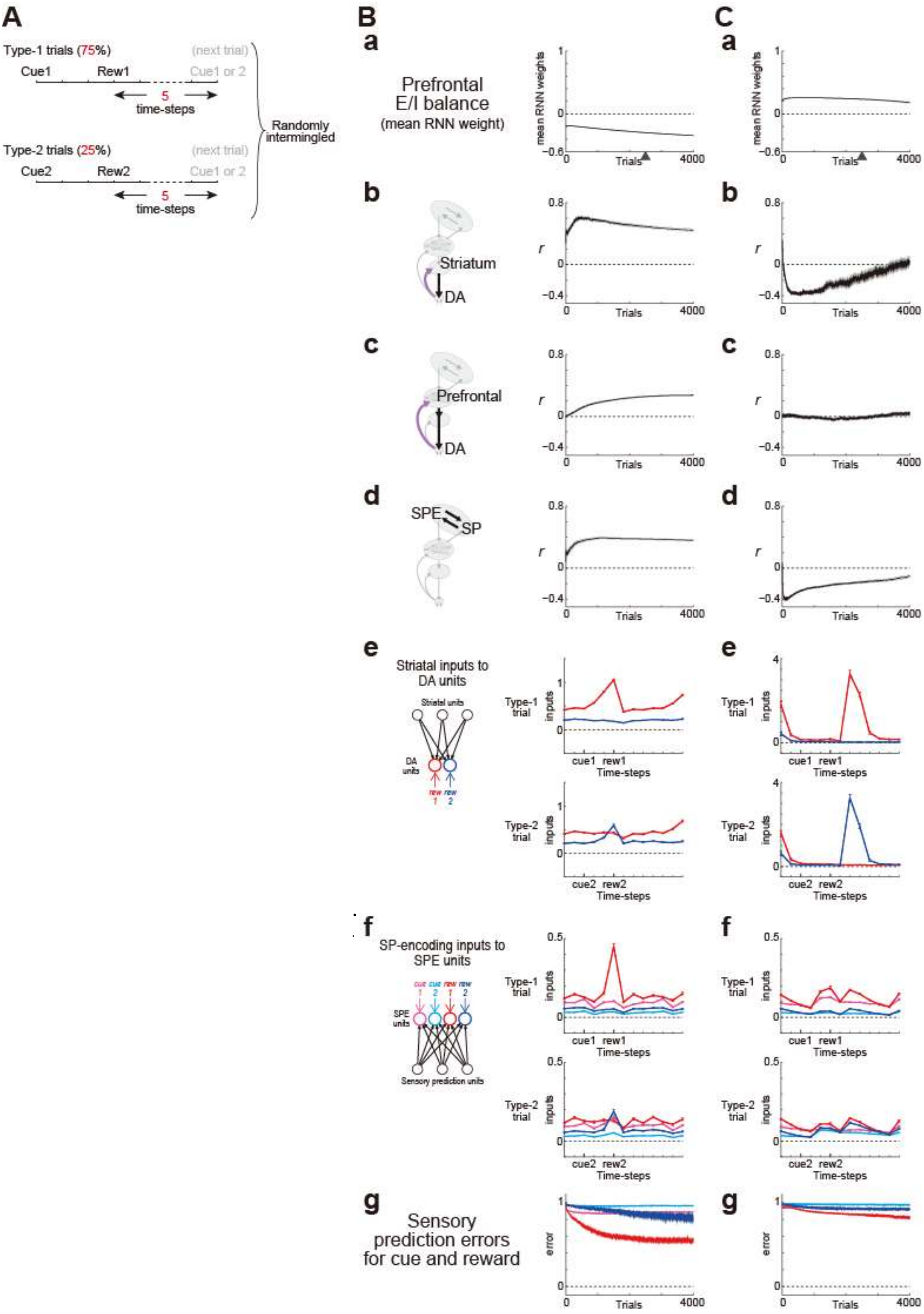
Model’s behavior in a variant task, in which the probabilities of type-1 and type-2 trials were changed to 75% and 25%, respectively, and inter-trial-interval was fixed to be five time-steps. **(A)** The variant task. **(B)** Behavior of the model with inhibition-dominant initialization of the RNN weights. **(a-f)** Configurations are the same as those in Fig. 2a-f. **(g)** Across-trial evolution of the SPE for cue 1 (magenta), cue 2 (light-blue), reward 1 (red), or reward 2 (blue). **(C)** Behavior of the model with excitation-dominant initialization of the RNN weights.

**Figure S4.**
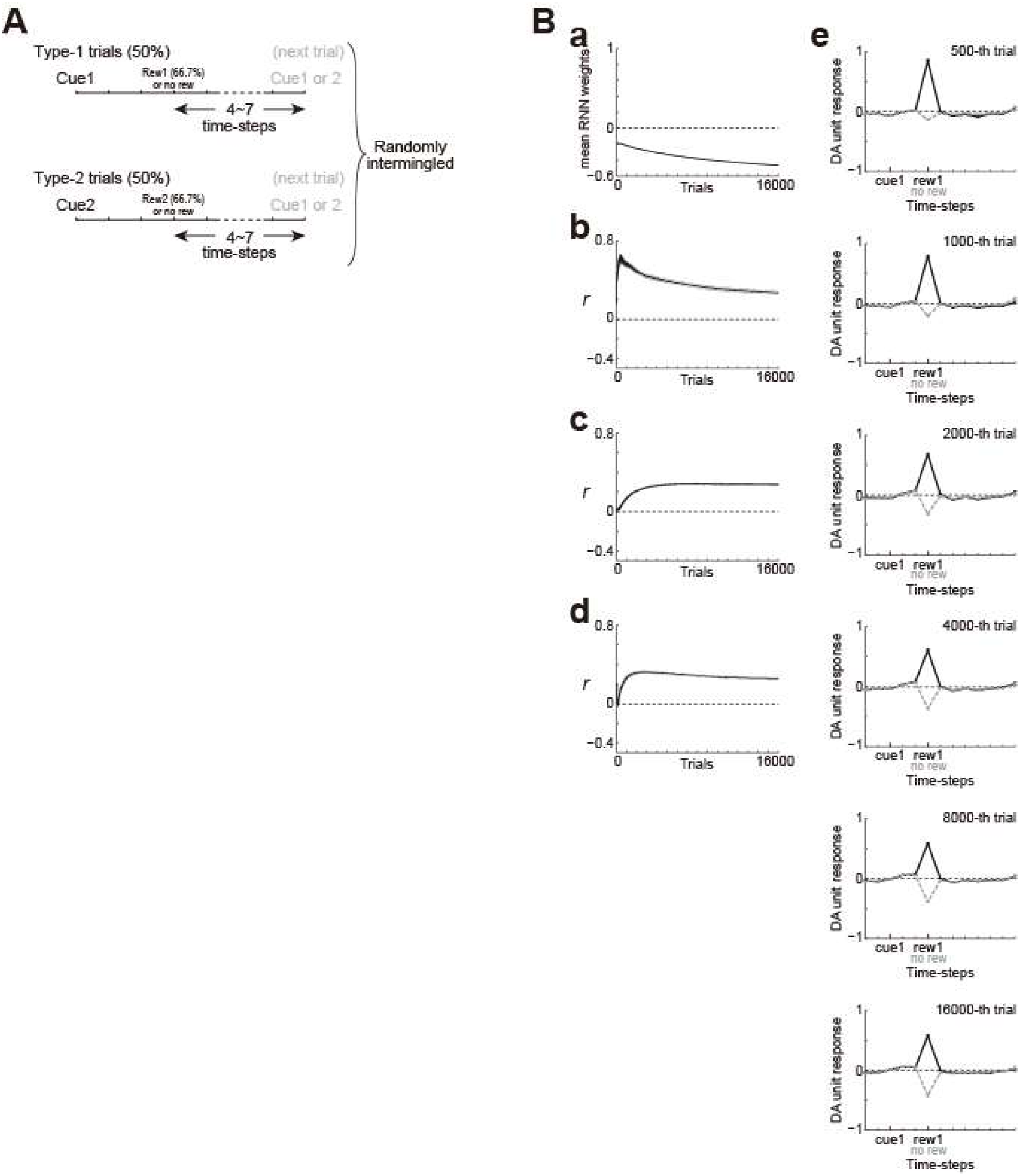
Model’s behavior in another variant of the original task, in which reward was probabilistically given in 2 out of 3 trials. **(A)** The variant task. **(B)** Behavior of the model with inhibition-dominant initialization of the RNN weights. **(a-d)** Configurations are the same as those in Fig. 2a-f. **(e)** Response of the DA unit that received information of reward 1 in the second-last rewarded (black lines) or not-reward (gray dashed lines) type-1 trials within 500, 1000, 2000, 4000, 8000, or 16000 trials was plotted.

